# 3D chemical imaging by oblique light-sheet nonlinear optical microscopy

**DOI:** 10.64898/2026.12.15.774436

**Authors:** Gwanjin Lee, Jung-Hee Kim, Kyeong-Min Lee, JaeDong Lee, Sang-Hyuk Lee, Hyunmin Kim

## Abstract

Label-free, chemical-specific volumetric microscopy has been a longstanding goal in bioimaging to reveal the native three-dimensional structures and dynamics of biological systems. Light-sheet microscopy enables minimally phototoxic volumetric imaging, and the oblique light-sheet (OLS) technique improves imaging speed and sample accessibility. However, light-sheet microscopy, primarily fluorescence-based, has not extended to label-free, chemical-specific nonlinear optical microscopy (NLOM). Here, we report a new microscopy that integrates oblique light-sheets with NLOM, such as coherent anti-Stokes Raman scattering (CARS), to enable efficient volumetric chemical-contrast imaging based solely on intrinsic molecular vibrations. Notably, OLS-CARS microscopy does not suffer from Gouy-phase-originated dark artifacts, unlike conventional point-scanning CARS microscopy, thereby more reliably depicting underlying three-dimensional structures. We validated OLS-NLOM’s imaging capability across biological models of varying complexity, from onion epidermal cells to 3T3-L1 adipocytes to renal mesangial cell spheroids, including visualization and tracking of three-dimensional lipid droplet dynamics within live cellular/multicellular samples in a label-free, chemical-specific manner.

## INTRODUCTION

Chemical-specific imaging of three-dimensional structures and dynamics is essential for understanding biological processes in bulky specimens such as organoids and tissues (*1, 2*). Fluorescence microscopy, which relies on fluorescent probes that selectively label biomolecules of interest, has been widely used for chemical-specific imaging across biological sciences. In particular, light-sheet fluorescence microscopy enables rapid, minimally phototoxic volumetric imaging with an effective optical sectioning scheme that confines excitation to a thin plane while simultaneously capturing fluorescence images from the illuminated plane with a camera (*1, 3–6*). However, conventional light-sheet microscopies, which use two separate orthogonal illumination and detection objective lenses, constrain sample mounting and optical access near the objectives (*6, 7*). To overcome this limitation, Dunsby introduced oblique light-sheet (OLS) microscopy (*8*), in which a single objective lens both generates a tilted excitation light sheet and collects fluorescence, with the tilted image plane relayed to a camera without distortion by remote focusing (*9*). This technique has been further improved to increase image resolution, acquisition speed, collection efficiency, and field of view, making OLS microscopy a powerful volumetric imaging tool for biological sciences (*10–13*).

However, most light-sheet microscopy methods are fluorescence-based and therefore depend on fluorophore labeling, which complicates sample preparation, introduces photobleaching-related limitations, and could potentially perturb native biological processes (*14*). On the other hand, vibrational imaging provides label-free chemical contrast based on intrinsic molecular vibrational modes (*15, 16*). Coherent Raman scattering microscopy has become a particularly useful imaging tool in biological sciences, beginning with the introduction of coherent anti-Stokes Raman scattering (CARS) microscopy (*17, 18*) and followed by the development of stimulated Raman scattering (SRS) microscopy (*19*). Notably, SRS microscopy has expanded its use in biology due to background-free contrast and signals that can be interpreted more quantitatively (*15, 16, 19, 20*). Recently, several approaches for three-dimensional coherent Raman imaging have been proposed, including Bessel-beam excitation and sample rotation-based tomography (*21–25*). However, coherent Raman imaging in the light-sheet geometry, which would be suitable for rapid volumetric image acquisition, has not yet been reported.

In this work, we integrated oblique light-sheet (OLS) microscopy and nonlinear optical microscopy (NLOM) to develop a new multimodal microscopy termed ‘OLS-NLOM’, enabling label-free, chemical-specific volumetric imaging of bulky biological specimens. By generating two spatiotemporally overlapping oblique light sheets of high peak powers from a pump and a Stokes beam, we could rapidly acquire a series of axially sectioned wide-field CARS and two-photon fluorescence (TPF) images to reconstruct dual-color volumetric images. Remarkably, OLS-CARS volumetric images are free of the Gouy phase-shift-induced dark artifact (*26*) typically observed in conventional CARS microscopy, as confirmed by theoretical calculations, and thus depict real three-dimensional structures more reliably. Using OLS-NLOM, we could examine characteristic biochemical structures of varying complexity, including onion epidermal cell walls, 3T3-L1 adipocytes, and renal mesangial cell spheroids (RMCSs). We further demonstrated the potential of OLS-NLOM as a powerful bioimaging tool by tracking the three-dimensional dynamics of lipid droplets (LDs) within live cellular and multicellular systems in a label-free manner.

## RESULTS

### Concept of OLS-NLOM

We integrated the oblique light-sheet fluorescence microscopy technique into ultrafast nonlinear optical imaging (Fig. 1, fig. S1, and Materials and Methods). In OLS-NLOM, efficient nonlinear optical signal generation requires precise spatiotemporal overlapping of two femtosecond light-sheet pulses (pump, 680–1300 nm, ∼120 fs full width at half maximum (FWHM); Stokes, 1040 nm, ∼220 fs FWHM) within the sample space (Fig. 1A). Therefore, we employed a translational stage and a liquid lens to optimize the spatiotemporal overlapping of the pump and Stokes beams with compensating for chromatic aberrations in the optical system (figs. S2 to S4).

**Fig. 1.**
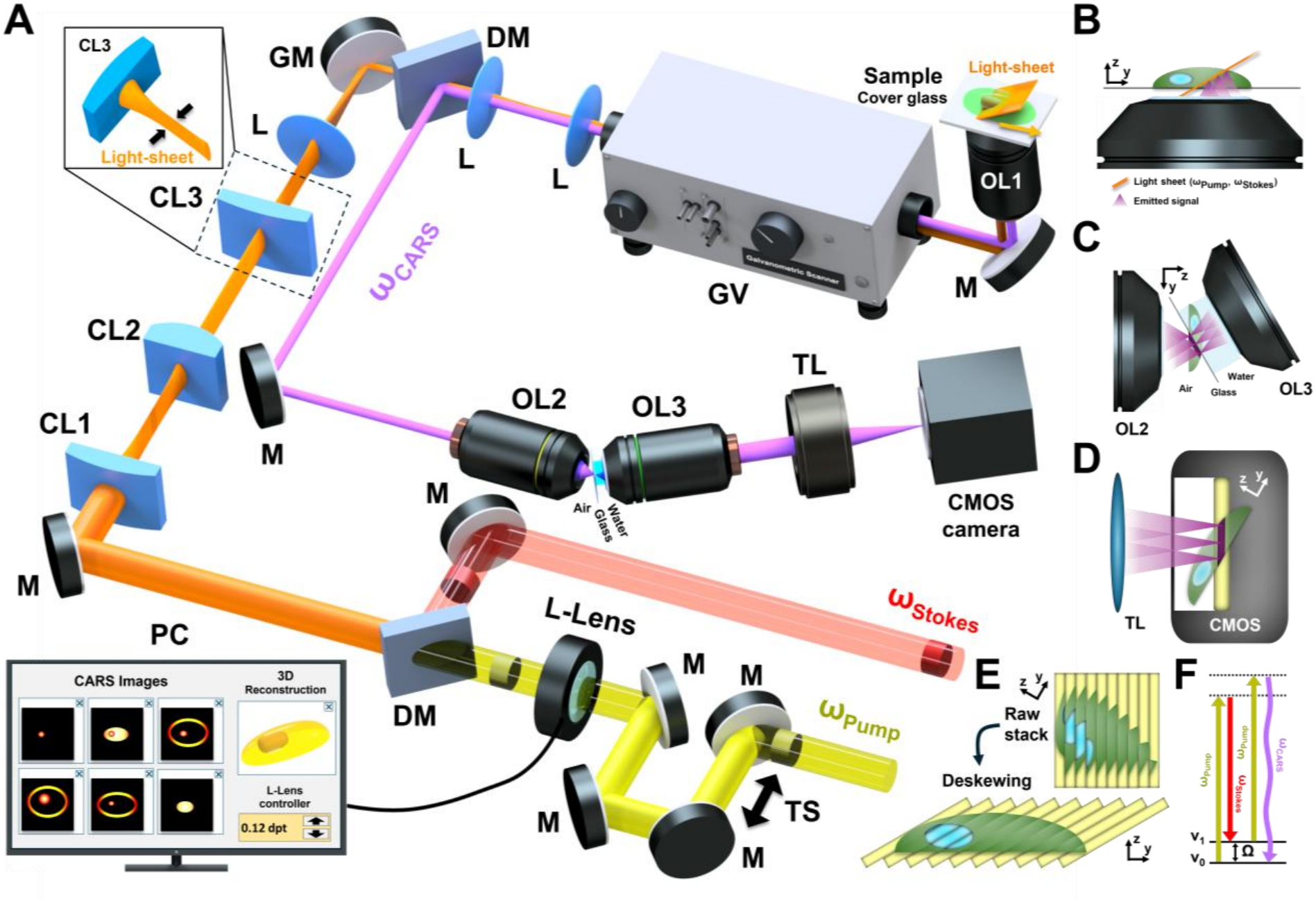
Schematics of oblique light-sheet nonlinear optical microscopy (OLS-NLOM). (**A**) Optical path of OLS-NLOM. TS, translational stage; M, mirror; GM, light-sheet positioning gimbal mirror; DM, dichroic mirror; CL, cylindrical lens; L, lens; GV, galvanometric scanner; OL, objective lens; TL, tube lens; L-lens, liquid lens. (**B**) Schematic of light-sheet excitation and emission at the sample plane. (**C**) Schematic of the remote focusing system to compensate for the light sheet’s tilted angle. (**D**) Schematic of the wide-field image formation on a camera sensor. (**E**) Schematic of the de-skewing algorithm. (**F**) Energy diagram of the CARS process.

Nonlinear optical processes require higher peak power densities than fluorescence processes. In point-scanning CARS (PT-CARS) microscopy with picosecond pulses, a peak power density above 10^10^ W/cm^2^ yields approximately 10 signal photons per microsecond at 80-MHz excitation pulse rate, which is sufficient for high-speed imaging (∼4 μs per pixel) of lipid membranes (*27*). However, our femtosecond excitation yields at most 50-fold fewer signal photons than the picosecond excitation used in a previous study (*27*), despite comparable peak power density, because the detected CARS signal scales with pulse duration. Moreover, the light-sheet geometry further constrains the angular spectrum of the incident light’s wave vector, imposing a more restrictive phase-matching condition (*28*). Therefore, to optimize power density, we generated tightly focused light sheets at the sample plane using a high-numerical-aperture objective lens. The resulting light sheets exhibit an approximate width of 20 μm, a thickness of 0.4 μm, and a uniform length of 30 μm (figs. S1, S2, and S7), generating peak power densities of 3–4×10^10^ W/cm^2^ for the pump beam and 1–2×10^10^ W/cm^2^ for the Stokes beam at the sample plane. Importantly, however, the light-sheet geometry simultaneously and uniformly excites chemical oscillators within a much larger interaction volume (∼20 × 0.4 × 30 μm^3^ per section) for tens to hundreds of milliseconds under typical imaging conditions, whereas PT-CARS probes only ∼0.5 × 0.5 × 2–3 μm^3^ per pixel for dwell times ranging from a few to several tens of microseconds. As a result, OLS-CARS provides more than three orders of magnitude greater cumulative light-matter interaction than PT-CARS, at a comparable 2D image acquisition speed.

Nonlinear optical processes occur within a light sheet tilted by 30 degrees relative to the coverslip, and the generated signals are relayed as shown in Fig. 1 (B to D). The secondary and tertiary objective lenses, OL2 and OL3, in the remote-focusing system are tilted to match the angle of the oblique light sheet so that signals from the oblique plane are correctly projected onto the CMOS camera while maintaining high collection efficiency through the refraction geometry at the air–water interface (*10*). The stack of 2D sectional images acquired by galvanometric scanning is de-skewed for three-dimensional reconstruction (*11*), yielding volumetric OLS-CARS and OLS-TPF images (Fig. 1E). When the energy difference between the pump and Stokes beams is resonant with a molecular vibrational frequency, the coherent molecular vibration is induced, resulting in the generation of a CARS signal (Fig. 1F). This mechanism enables label-free, chemically specific volumetric imaging when combined with OLS microscopy. Moreover, the pump beam alone can excite visible fluorophores via nonlinear two-photon processes to generate OLS-TPF images.

### OLS-NLOM imaging of microparticles

To evaluate the performance of OLS-NLOM, we first imaged microparticles embedded in agarose gel. Figure 2 (A and B) shows three-dimensional OLS-TPF images of 500 nm fluorescent beads using only 802 nm pump beam light sheet with ∼20 μm width (x-axis), ∼15 μm axial depth (z-axis), and ∼100 μm galvanometric mirror scan range (y-axis). Figure 2 (C and D) shows three-dimensional OLS-CARS images of 3 μm polystyrene (PS) beads, acquired using both 802 nm pump and 1040 nm Stokes beams with the pump-Stokes frequency difference tuned to the 2,853 cm^−1^ vibrational resonance (fig. S5). Comparison with PT-CARS reveals nearly no axial distortion in OLS-CARS images (fig. S4), indicating that the oblique light-sheet angle is well matched to the tilt angles of OL2 and OL3, and also the Herschel condition is well satisfied. The OLS-CARS spectrum matches the pump-Stokes energy difference, and its intensity scales quadratically with pump power and linearly with Stokes power, consistent with the conventional CARS process (Fig. 2E). Despite the propagation of two femtosecond pulses through multiple relay optics, the cross-correlation of OLS-CARS is approximately 350 fs, indicating negligible distortion of the temporal pulse shape (Fig. 2F and fig. S6).

**Fig. 2.**
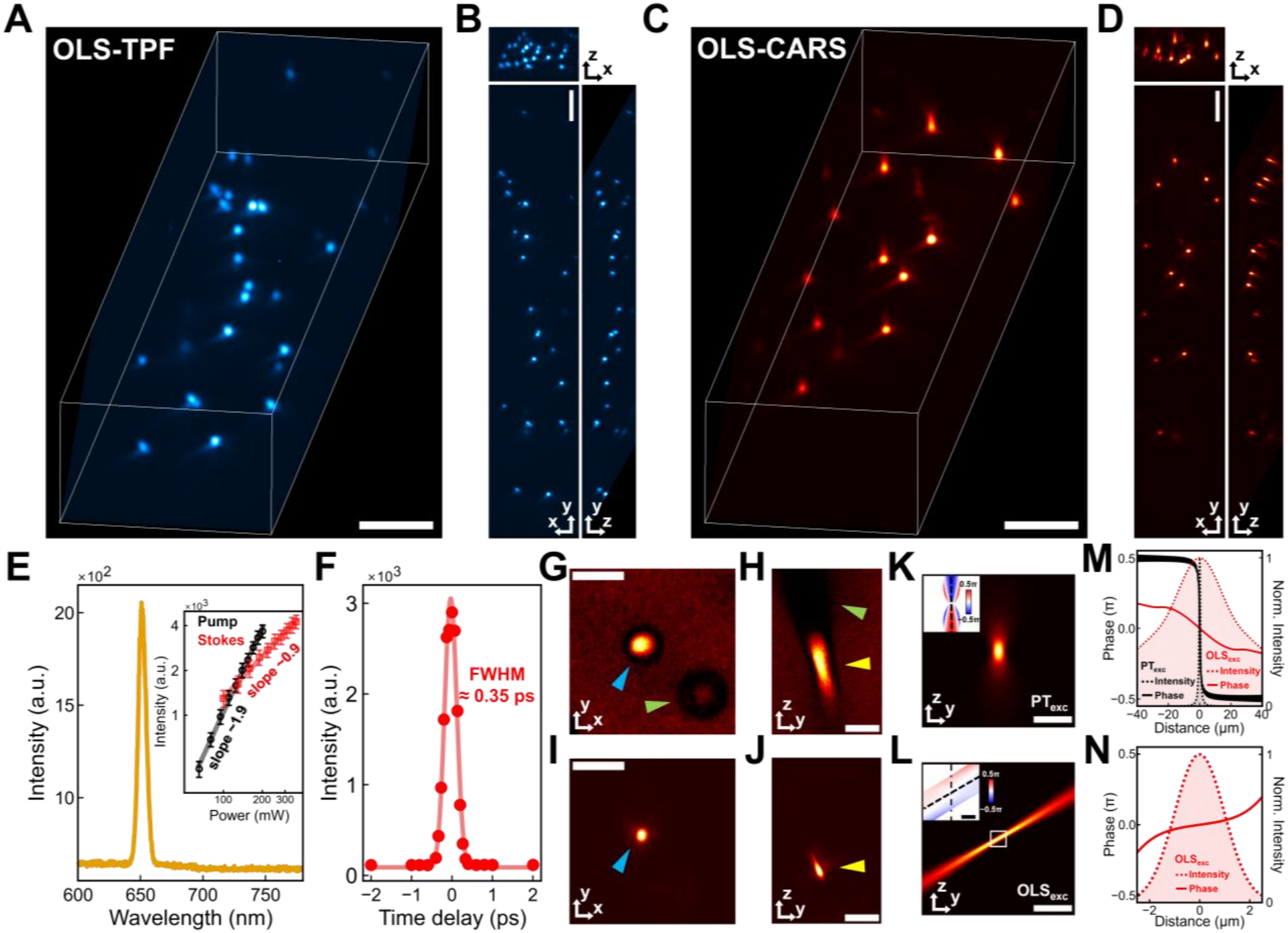
OLS-TPF and OLS-CARS imaging of microparticles. (**A** and **B**) OLS-TPF images of 500-nm fluorescent beads (ex: 660 nm; em: 680 nm) embedded in agarose gel using an 802 nm pump beam: (A) three-dimensional view; and (B) maximum-intensity projection view. (**C** to **F**) OLS-CARS imaging of 3 μm PS beads embedded in agarose gel, acquired with the pump-Stokes frequency difference tuned to the 2853 cm^−1^ vibrational resonance: (C) three-dimensional view; (D) maximum-intensity projection view; (E) spectrum and laser power dependence; and (F) dependence on the pump-Stokes time delay. (**G** to **J**) Comparison of PT-CARS and OLS-CARS images of 3 μm PS beads: (G and I) lateral slice images of PT-CARS and OLS-CARS with blue arrow indicating the same particle; (H and J) axial slice images of PT-CARS and OLS-CARS with yellow arrow indicating the same particle. Green arrows indicate dark artifacts induced by the Gouy phase shift in the PT-CARS images. (**K** and **L**) Numerical calculations of the excitation PSF for PT-CARS and OLS-CARS, respectively. Insets show Gouy phase maps along the light-propagation direction. (**M**) Gouy phase shifts (solid lines) and normalized excitation PSF intensity profiles (dashed lines) for PT-CARS (black) and OLS-CARS (red) along the black dashed lines, corresponding to the propagation directions indicated in the insets in (K) and (L). (**N**) Gouy phase shift (solid line) and normalized excitation PSF intensity profile (dashed line) for OLS-CARS along the black dash-dotted line indicated in the inset of (L), corresponding to the z-direction. Scale bars, 10 μm [(A) to (D)], 5 μm [(G) to (J)], 2 μm [(K) and inset in (L)], 20 μm (L).

We compared PT-CARS and OLS-CARS images of 3 μm PS beads embedded in agarose gel (Fig. 2, G to J). PT-CARS shows dark artifacts (green arrows in Fig. 2, G and H), which are well known to arise from destructive interference between the resonant CARS signal from the target object and the nonresonant CARS signal from the surrounding medium due to the Gouy phase shift in the excitation point spread function (PSF) (*26*). In contrast, OLS-CARS images are nearly free of such artifacts and more reliably depict the actual objects in three dimensions (Fig. 2, I and J). To better understand the suppression of dark artifacts in OLS-CARS, we performed numerical calculations (*29, 30*) of the excitation PSF for both point-scanning (Fig. 2K) and oblique light-sheet geometries (Fig. 2L) and plotted their Gouy phase changes in position along the light propagation direction (Fig. 2M). Our calculated Gouy phase change profile for the point-scanning geometry is consistent with previous theoretical and experimental results (*31*), exhibiting a sharp phase shift from π/2 to −π/2 (i.e., a π-phase shift) across the focus over a short length scale (Fig. 2M, black curve). In contrast, the oblique light-sheet geometry shows a much more gradual phase shift from π/4 to −π/4 (Fig. 2M, red curve), consistent with a previous study (*32*). Moreover, even along the detection direction (z-direction) in the oblique light-sheet microscopy, the Gouy phase remains nearly unchanged within the z-directional FWHM of the oblique light-sheet excitation PSF (Fig. 2N). Consequently, the Gouy phase is nearly constant over the uniform light-sheet region. Therefore, the lack of an abrupt π-phase shift in the OLS geometry explains why OLS-CARS images are free of the artifactual dark rings caused by Gouy-phase-shift-induced destructive interference.

In addition, OLS-CARS substantially improved axial resolution as compared with PT-CARS (fig. S4). Our OLS-CARS system features lateral resolution of ∼0.8 to 0.9 μm and axial resolution of ∼0.9 to 1.0 μm, as measured from oblique light-sheet four-wave mixing images of 30–50 nm silicon nanoparticles embedded in agarose gel (fig. S7).

### OLS-CARS imaging of onion cell walls

During its early development, CARS microscopy was first applied to biological samples to image onion skin cells soaked in D_2_O in the 2450 cm^−1^ spectral region, using a raster-scanned picosecond laser in a noncollinear focusing geometry (*18*). Following this work, we selected onion epidermal cells as the first biological target for OLS-CARS because their large size and characteristic cell wall structure would facilitate OLS-CARS bioimaging. Large field-of-view three-dimensional OLS-CARS images of onion epidermal cell walls at the CH_2_-stretch vibration were obtained using a multi-area image stitching method (Fig. 3A, fig. S8, and Materials and Methods). A two-dimensional axial slice of the OLS-CARS image (Fig. 3B) shows a resolution superior to the corresponding PT-CARS image (Fig. 3C). The poor axial resolution of PT-CARS causes the cell walls to appear abnormally elongated along the axial direction. Besides, PT-CARS images suffer from dark artifacts induced by the Gouy phase shift (blue arrows in Fig. 3, C and E and movies S1 and S2), especially exacerbated at cell-to-cell boundaries. The Gouy-phase-originated background difference between bright and dark regions reaches approximately 45% of the resonant peak intensity in PT-CARS, as shown in the axial line profile (Fig. 3D), greatly diminishing the resonant CARS signal contrast as compared to OLS-CARS.

**Fig. 3.**
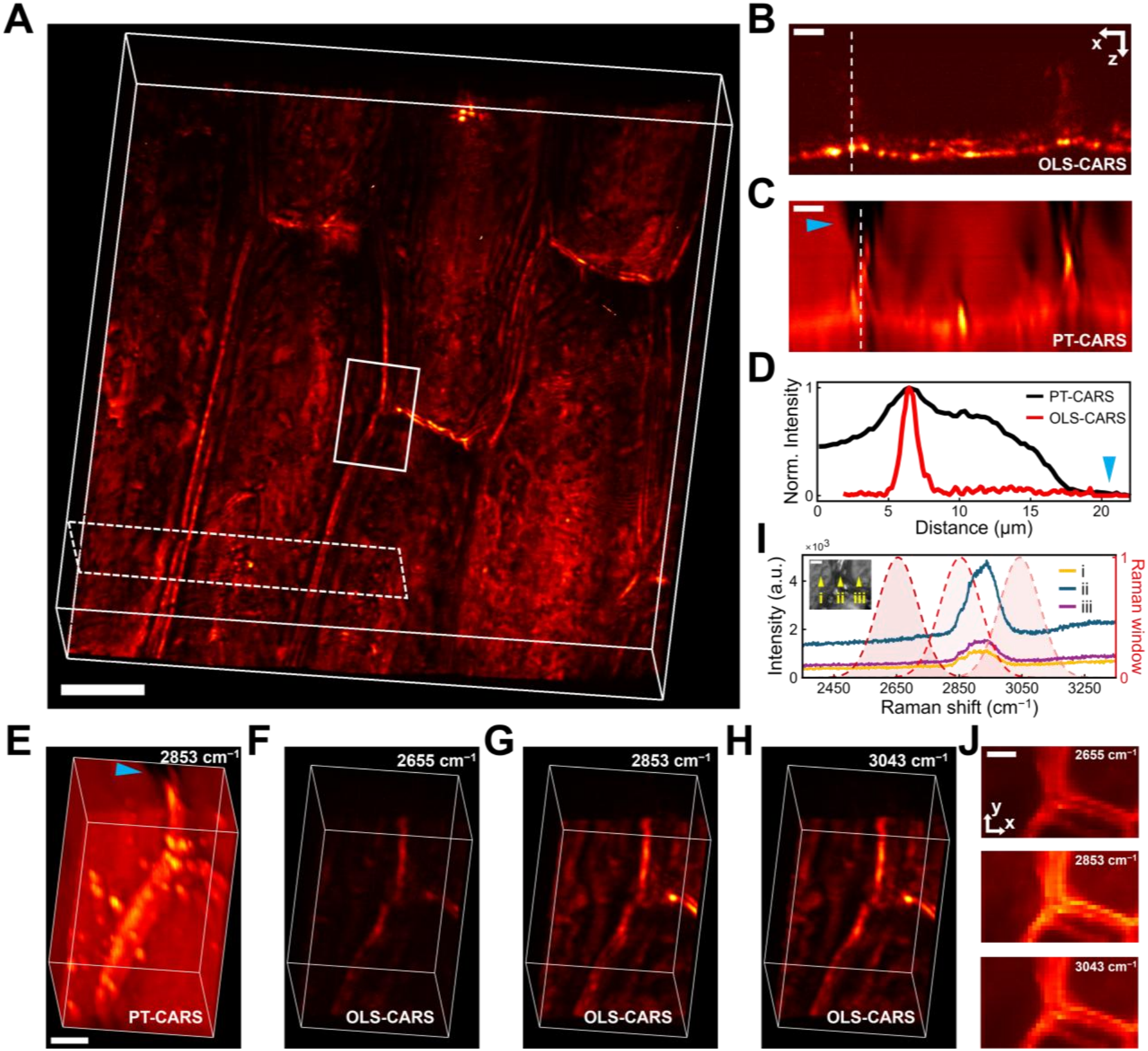
OLS-CARS imaging of onion epidermal cell walls. (**A**) A three-dimensional OLS-CARS image of onion epidermal cell walls in water, acquired with the pump-Stokes frequency difference tuned to the 2853 cm^−1^ vibrational resonance. (**B** and **C**) xz slice images of OLS-CARS and PT-CARS, respectively, corresponding to the dashed region in (A). The blue arrow indicates dark artifacts. (**D**) Axial line profiles of OLS-CARS and PT-CARS images of onion epidermal cell walls, acquired along the white dashed lines in (B and C). The blue arrow shows dark artifacts in (C). (**E**) PT-CARS image of the region corresponding to the white box in (A). (**F** to **H**) OLS-CARS images acquired with pump-Stokes resonance centers at 2655 cm^−1^, 2853 cm^−1^, and 3043 cm^−1^, respectively, from the same region as the white box in (A). (**I**) Raman spectra of onion epidermal cell walls. The inset shows a bright-field image of the region used for Raman mapping, where regions i and iii correspond to basal-surface and region ii corresponds to a vertically oriented cell wall. The red-filled areas under the dashed curves denote the Raman windows centered at 2655, 2853, and 3043 cm^−1^. (**J**) Reconstructed image using window-weighted Raman intensity from the Raman mapped area shown in the inset of (I). Scale bars, 20 μm (A), 5 μm [(B), (C), and (E)], and 10 μm [(I) and (J)].

To test the chemical specificity of OLS-CARS, we compared images acquired with three different pump-Stokes resonances at 2655 cm^−1^, 2853 cm^−1^, and 3043 cm^−1^ (Fig. 3, F to H), with the wavelength-dependent transmissions of optical components and the CMOS camera’s quantum efficiency corrected (Materials and Methods), which showed a notably weaker signal at 2655 cm^−1^ but comparable signals between 2853 cm^−1^ and 3043 cm^−1^. Because of the broad spectral bandwidths of femtosecond pump and Stokes pulses (Fig. 3I, dashed curves), the chemical sensitivity is expectedly lower than that of picosecond CARS microscopy, although our OLS-CARS images still show overall spectral dependence (Fig. 3, F to H). To further validate the chemical specificity of OLS-CARS, we acquired spontaneous Raman spectra of onion epidermal cell walls (Fig. 3I), which showed CH_2_-stretch-related peaks alongside the autofluorescence background, consistent with previous results (*33, 34*). Integration of the spontaneous Raman signal over the pump-Stokes Raman spectral windows corresponding to the resonances at 2655 cm^−1^, 2853 cm^−1^, and 3043 cm^−1^ provides the predicted chemical dependence of our OLS-CARS system on the basis of spontaneous Raman mapping (Fig. 3J and Materials and Methods) (*35*), which indeed is consistent with the χ^(3)^_CARS_-based OLS-CARS images (Fig. 3, F to H).

### OLS-NLOM imaging of 3T3-L1 adipocytes

To validate the cellular-level imaging performance of OLS-NLOM, we used 3T3-L1 adipocytes, a well-established adipogenesis model that provides strong CARS contrast from the abundant intracellular lipid droplets (LDs) (*36, 37*). LDs are generally known to exhibit a CH_2_ symmetric-stretch peak at around 2850 to 2855 cm^−1^, and Nan et al. previously reported a distinct peak near 2845 cm^−1^ by measuring the pump-wavelength dependence of the CARS signal under a 5-ps narrow-bandwidth pump condition (*36*). On this basis, we first examined the chemical sensitivity of OLS-CARS images for LDs (red in Fig. 4, A to C). Despite the use of femtosecond pulses, OLS-CARS nevertheless captures the chemical specificity of LDs. In addition, OLS-TPF images of Hoechst 33342-stained nuclei (cyan in Fig. 4, A to C) could be acquired along with OLS-CARS by switching between CARS and TPF filters mounted on a motorized filter wheel (figs. S1 and S9), enabling visualization of both LDs and nuclei via multimodal imaging capability of OLS-NLOM (Fig. 4, A to G and fig. S10). Two-color OLS-NLOM images show superior resolution in all three dimensions, clearly resolving individual LDs that are too close to be resolved in PT-NLOM images, without the dark artifacts arising from Gouy phase shift, unlike PT-NLOM images (Fig. 4, D to G). Notably, the dark artifacts do not appear in PT-TPF, even though it uses the same raster-scanning image acquisition mode as PT-CARS (Fig. 4G and movie S3). This result is consistent with the coherent nature of CARS, in contrast to the incoherent nature of TPF, which makes CARS imaging more susceptible to phase-dependent interference with the nonresonant background CARS signal of the surrounding medium (*26*).

**Fig. 4.**
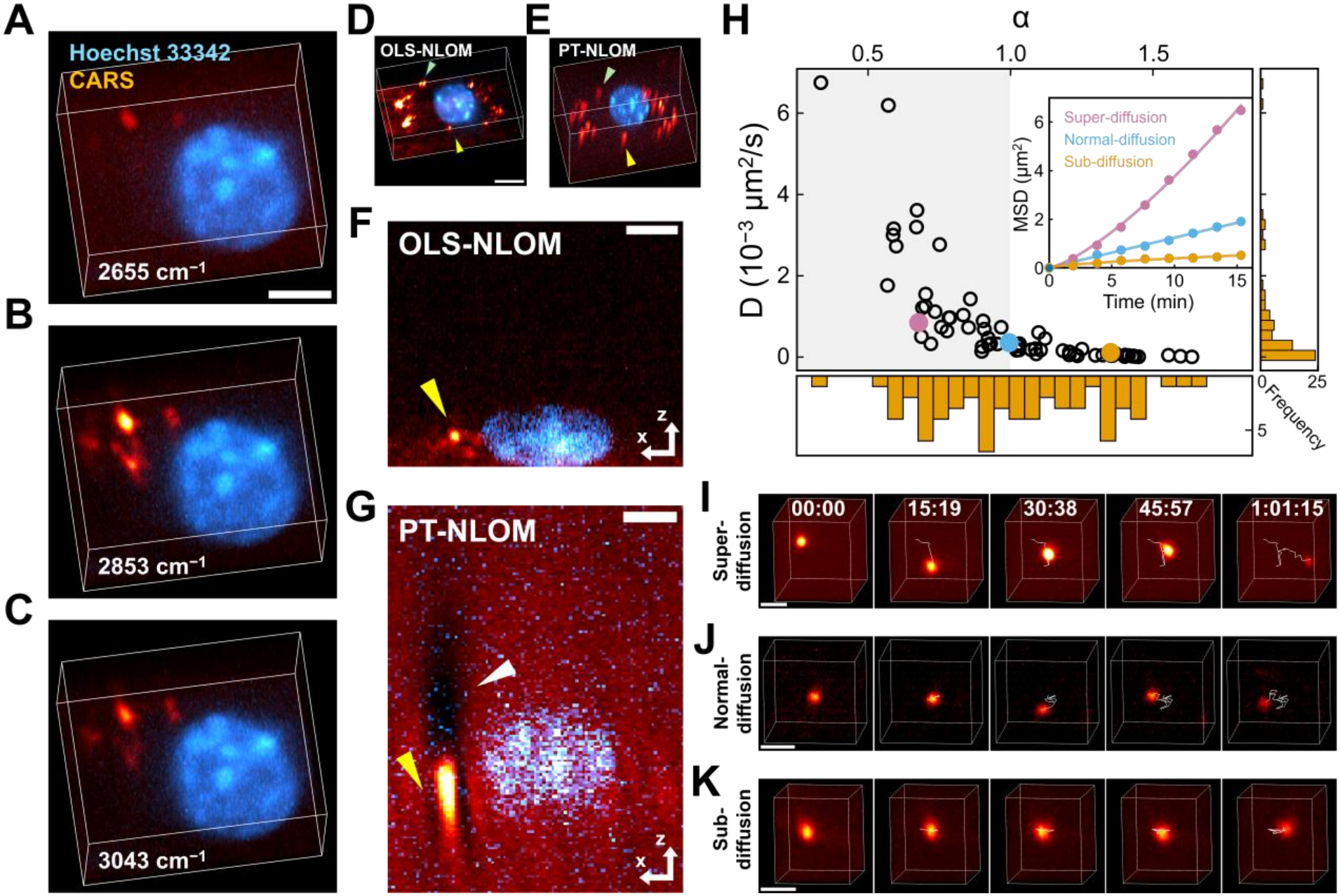
OLS-NLOM imaging of 3T3-L1 adipocytes. (**A** to **C**) OLS-TPF (cyan) and OLS-CARS (red) images acquired with pump-Stokes resonance centered at 2655 cm^−1^, 2853 cm^−1^, and 3043 cm^−1^ for a fixed 3T3-L1 adipocyte. (**D** and **E**) OLS-NLOM and PT-NLOM images of a fixed 3T3-L1 adipocyte in the same region, respectively, acquired with the pump-Stokes frequency difference tuned to the 2853 cm^−1^ vibrational resonance. The green and yellow arrows indicate LDs resolved with higher resolutions in OLS-CARS. (**F** and **G**) Slice images of OLS- and PT-NLOM, respectively. The yellow arrows indicate the LD corresponding to the yellow arrows in (D and E). The white arrow indicates the dark artifact induced by the Gouy phase shift in PT-CARS. (**H**) Mean-squared displacement analysis of LDs in live 3T3-L1 adipocytes. Diffusion coefficients and anomalous diffusion exponents were obtained from analyzing 66 distinct LDs. The inset shows representative MSD(t) plots for three diffusion types. (**I** to **K**) Time-lapse images showing the three different types of LD dynamics corresponding to the inset of (H). Scale bars, 5 μm [(A), (F), and (G)], 10 μm (D), and 3 μm [(I) to (K)].

We next performed live-cell OLS-CARS to study three-dimensional intracellular dynamics of LDs within 3T3-L1 adipocytes. Based on the relatively slow intracellular motion of LDs, whose diffusion constant was typically measured to be less than 1 μm^2^/min in previous studies (*38*), we acquired time-lapse OLS-CARS images of LDs at 0.96 to 1.91 min/volume acquisition speed for 30 min to 1 hour to evaluate LD dynamics and diffusion behavior. A total of 66 distinct three-dimensional LD trajectories that remained continuously trackable throughout the imaging period were obtained from analyzing the image stacks with publicly available software (*39*). For quantitative analysis of LD dynamics, we calculated the mean-squared displacement (MSD) for each trajectory over time and fitted the data to a power-law function, MSD(*t*) = 6*Dt*^α^, where *D* is the diffusion coefficient, and α is the anomalous diffusion exponent (Fig. 4H) (*40–42*). The average diffusion coefficient and anomalous diffusion exponent are determined to be (0.83 ± 1.34) ×10^−3^ μm^2^/s, and 1.02 ± 0.30, respectively, but the anomalous diffusion exponents are widely distributed across the regimes of sub-diffusion (α < 1), normal-diffusion (α ≈ 1), and super-diffusion (α > 1). This indicates the involvement of various cellular processes coupled to the localization and active transport of LDs in addition to Brownian motion, as shown more clearly in the individual trajectories (Fig. 4, I to K, fig. S11, and movies S4 to S6). Our results are also consistent with relevant previous studies (*41*).

### OLS-NLOM imaging of RMCSs

Lastly, we applied OLS-NLOM to renal mesangial cell spheroids (RMCSs), a large, complex multicellular system whose three-dimensional inner structure is much more challenging to image than that of a single cell. RMCSs were cultured to form ∼115 μm-diameter spherical shapes with a very small area of contact with the coverslip surface, making it challenging to image their inner centers with our current-generation OLS-NLOM microscope, which has only ∼15 μm of axial imaging depth due to practical limitations (Materials and Methods and fig. S1C). However, incubating RMCSs on a flat coverslip for 4–8 hours facilitated cell adhesion to the surface, inducing RMCSs to develop a meniscus that bridges between a spherical and a flat surface (*43, 44*). Therefore, to visualize nuclei and LDs inside the spheroid, we positioned the lower boundary of the OLS-CARS imaging volume ∼15 μm above the coverslip-facing bottom surface of the RMCS (Fig. 5A and figs. S12 and S13). OLS-TPF images of nuclei reveal large circular organizations of multi-layered cells. OLS-CARS images reveal bright spots and patches of varying sizes distributed within RMCSs, showing chemical specificity with pronounced contrast at 2853 cm^−1^ (Fig. 5, B to D). This matches the characteristic spectral response of CH_2_-stretch signals associated with LDs (*36*), and thus the OLS-CARS images represent LDs in the RMCSs, as previously reported for renal mesangial cells (*45, 46*). Notably, the OLS-CARS signal remains relatively bright at deeper axial positions, whereas the OLS-TPF signal is attenuated along the axial direction more rapidly (figs. S12 and S13), plausibly reflecting the lower light absorption by biological specimens at the longer CARS wavelength (λ_CARS_ = 655 nm) than at the TPF wavelength (λ_TPF_ = 480 nm) (*47, 48*). Dark artifacts induced by the Gouy phase shift become more prominent in PT-CARS for extended three-dimensional biological specimens, such as RMCS, distorting the intrinsic chemical contrast, whereas OLS-CARS shows superior image quality with no such artifacts (Fig. 5, E and F, and movies S7 and S8).

**Fig. 5.**
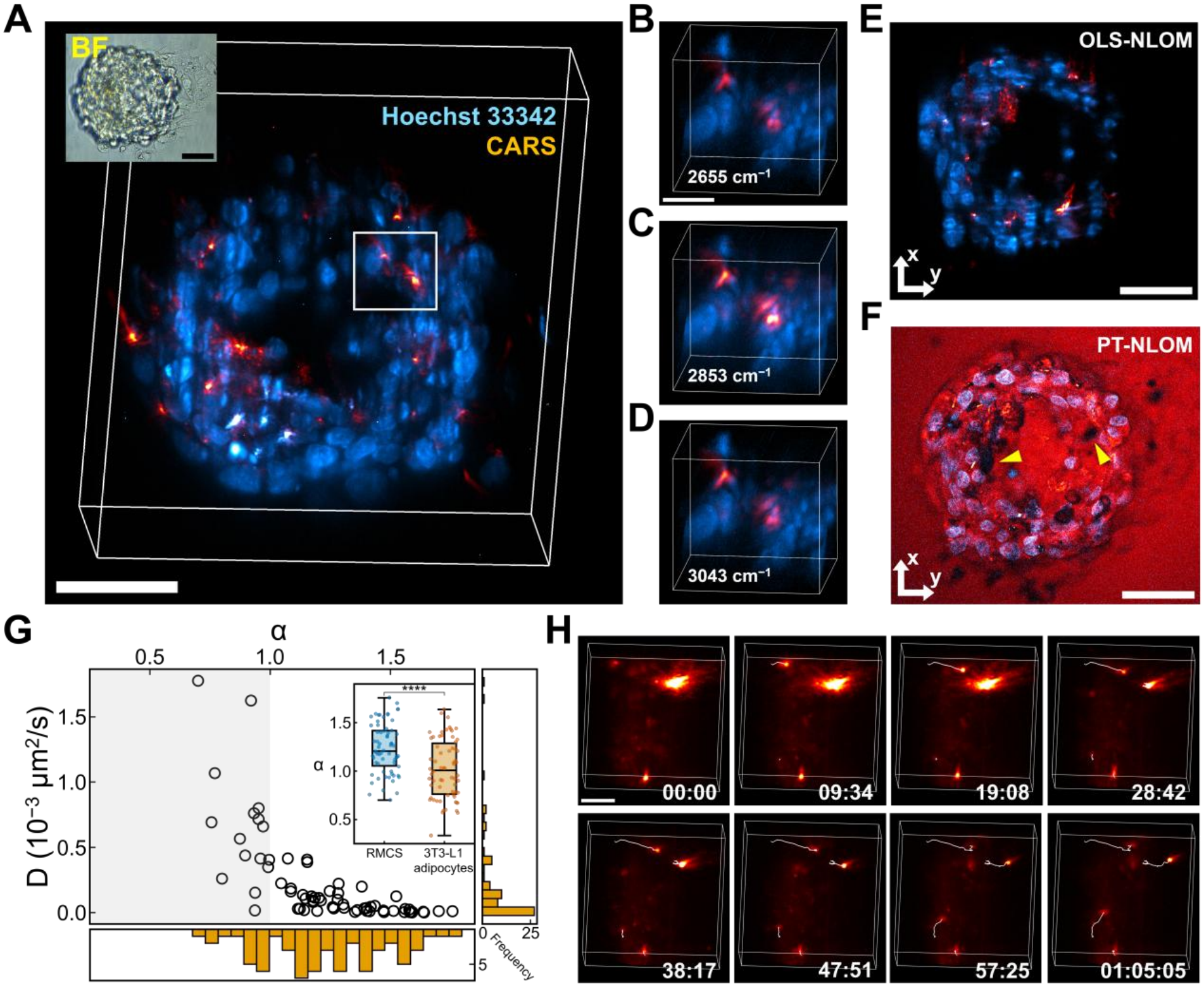
OLS-NLOM imaging of renal mesangial cell spheroids (RMCSs). (**A**) OLS-TPF (cyan) and OLS-CARS (red) images of a fixed RMCS, acquired with the pump-Stokes frequency difference tuned to the 2853 cm^−1^ vibrational resonance. The inset shows the corresponding bright-field (BF) image of RMCS. (**B** to **D**) OLS-NLOM images of the region outlined by the white box in (A), acquired with pump-Stokes resonance centered at 2655 cm^−1^, 2853 cm^−1^, and 3043 cm^−1^, respectively. (**E** and **F**) Slice images obtained by OLS-NLOM and PT-NLOM, respectively. The yellow arrows in (F) indicate dark artifacts induced by the Gouy phase shift in PT-CARS. (**G**) MSD analysis of 66 distinct LDs in live RMCSs. Inset data are presented as box-and-strip plots of anomalous diffusion exponent values from individual tracks (RMCSs, *n* = 66; 3T3-L1 adipocytes, *n* = 66). Statistical significance was determined using a two-tailed unpaired Welch’s *t*-test (\*\*\*\**P* < 0.0001). (**H**) Time-lapse images of LDs in an RMCS showing active transport. Scale bars, 40 μm [(A), (E), and (F)], and 10 μm [(B) and (H)].

We further analyzed the dynamics of 66 distinct LDs in live RMCSs using OLS-CARS imaging. We calculated a diffusion coefficient of (0.23 ± 0.35) × 10^−3^ μm^2^/s and an anomalous diffusion exponent of 1.23 ± 0.26 by MSD analysis (Fig. 5G). Like 3T3-L1 adipocytes, LD dynamics in RMCSs are distributed across the sub-, normal-, and super-diffusion regimes, consistent with active cellular dynamics and transport (Fig. 5H, fig. S14, and movies S9 and S10). Notably, the LD dynamics within RMCSs are more super-diffusive than within adipocytes in all three dimensions (Fig. 5G, inset, and fig. S15). The observed LD dynamics likely reflect multiple factors, including reduced focal adhesion and enhanced cell-cell interactions in the spheroid state (*49*), as well as previously reported rapid outgrowth cell movement toward the substrate during imaging on a stiff coverslip (*43, 44*).

## DISCUSSION

In this study, we developed OLS-NLOM, an oblique light-sheet-based nonlinear optical imaging method that enables label-free, chemical-specific volumetric imaging at high speed. This method revamps CARS microscopy by eliminating undesirable imaging artifacts in conventional PT-CARS arising from Gouy phase shifts and nonresonant background. In OLS-CARS, Gouy phase variation is reduced across the illuminated oblique light-sheet plane, fundamentally preventing destructive interference (Fig. 2, G to N). In addition, CARS emitters distributed along the light-sheet propagation direction are detected across different pixel areas of the CMOS camera rather than integrated into a single detector, thereby further preventing Gouy-phase-related dark artifacts.

SRS microscopy is also free of such imaging artifacts associated with PT-CARS and has been widely used in biological imaging. However, SRS suffers from limitations in image acquisition speed and phototoxicity because it relies on point-by-point detection of gain and loss in the input pulses via raster scanning of focused laser spots, which makes it technically challenging to incorporate wide-field volumetric imaging methods. In contrast, our OLS-CARS successfully implements high-speed, minimally invasive oblique light-sheet microscopy for the CARS process (Fig. 1F), which, in principle, can generate three-dimensional CARS images at a volumetric acquisition rate of 10 Hz, as previously reported for fluorescence imaging (*11*).

Using OLS-NLOM, we tracked the three-dimensional intracellular motion of LDs for ∼1 h within live single- and multi-cellular systems via two- and three-dimensional cell cultures, revealing distinctive LD dynamics that may reflect more active inter- and intra-cellular motion and processes related to LD for multi-cellular systems than an isolated cell (Figs. 4H and 5G). Overcoming limitations of conventional nonlinear optical microscopy, OLS-NLOM thus provides a new bioimaging tool for studying three-dimensional intracellular structures and their dynamics within complex biological specimens, such as tissues or organisms, in a label-free, chemical-specific, and minimally invasive manner.

Although we demonstrated the potential of OLS-NLOM for bioimaging in this work, additional studies are needed to enable its practical use in broader biological research. In our current OLS-NLOM setup that hybridizes a commercial laser-scanning microscope with a custom oblique light-sheet illumination/detection system, the exposure time per two-dimensional section image remains relatively long due to practical limitations in laser power and galvanometer control (Materials and Methods and fig. S1A). Besides, the femtosecond excitation in our current setup reduces chemical sensitivity due to its broader spectral bandwidth, though it offers advantages for studying ultrafast dynamics. Despite the current instrumental limitations, our results nevertheless support the utility of OLS-NLOM for biological imaging. Ultimately, a fully custom-built setup with picosecond-pulsed lasers could improve chemical selectivity and imaging speed, enabling broader applications in biological research.

The concepts and techniques of the oblique light-sheet (OLS) remain to be extended to other types of label-free nonlinear microscopy in the future, such as mid-infrared photothermal (MIP) microscopy (*50–52*), which has the unique advantage of larger vibrational absorption cross-sections than Raman scattering. Although wide-field detection schemes have recently been incorporated into MIP microscopy (*51, 52*), the development of OLS-MIP microscopy would further enable true volumetric photothermal imaging. In addition, OLS-NLOM can be generalized to other parametric nonlinear optical processes, including second-harmonic generation for collagen imaging (*53*), third-harmonic generation for structural interfaces (*54*), and infrared-driven vibrational sum-frequency generation for vibrational contrast (*55*). Furthermore, OLS-type microscopy can be extended to microendoscopic implementations (*56*), where integration with nonlinear optical imaging would enable *in situ*, label-free, chemical-specific imaging without sample preprocessing, potentially complementing conventional structural and optical imaging techniques, such as ultrasound and standard endoscopic imaging, for medical diagnostics (*57, 58*).

## MATERIALS AND METHODS

### Optical setup

The overall optical path is shown in fig. S1. We used a dual-output femtosecond laser based on a Yb-doped fiber laser (Insight DeepSee Dual, Spectra-Physics; 80 MHz). The laser emitted a fixed-wavelength Stokes pulse (1040 nm; full width at half maximum (FWHM), ∼220 fs) and a variable-wavelength pump pulse (680–1300 nm; FWHM, < ∼120 fs). Precise temporal alignment of the two pulse beams was achieved with a mechanical translation stage (SGSP46-500, Sigma-Koki) placed in the pump path. Their power and polarization were adjusted with a half-wave plate (HWP; ACWP-700-1000 for the pump and ACWP-1000-1600 for the Stokes, CVI) and a linear polarizer (Pol; PTOL-10.0-670-1064, CVI). The two beams were spatially combined by a dichroic mirror (DM; DMSP1000R, Thorlabs), and the beam diameters were reduced with a flip telescope (FL-f100; LA4663, Thorlabs and FL-f75; LA4716, Thorlabs) to ∼1.5 mm, allowing the beams to slightly overfill the back aperture of the objective lens for optimal PT-CARS imaging when the beams were routed directly towards a commercial two-dimensional galvanometric scanner (FV1200 linked with IX83, Olympus) with an intrinsic 3.6× magnification (*59, 60*).

OLS-CARS was incorporated into the existing PT-CARS system by using a flip mirror that could easily reroute the beams into a new optical path to generate oblique light sheets in the sample space or back into the PT-CARS beam path. To simplify the instrumentation, we used the same Olympus FV1200 galvanometric scanner to scan the light sheets for volumetric OLS-CARS imaging. However, the FV1200’s small optical aperture limited the light-sheet dimensions. Based on empirical trials, an optimal OLS-CARS system was developed under the given hardware constraints as follows. First, a 4f geometry composed of spherical lenses with focal lengths of 7.5 cm (L-f7.5; AC254-075-B, Thorlabs) and 3 cm (L-f3; AC254-030-B, Thorlabs) was used to reduce the beam size and correct any beam divergence caused by the long upstream optical path. Second, another 4f geometry composed of cylindrical lenses with focal lengths of 7.5 cm (CL-f7.5; LJ1703RM-B, Thorlabs) and 2 cm (CL-f2; LJ1328L1-B, Thorlabs) was used to reduce the beam diameter in the direction parallel to the optical table (i.e., lowering the numerical aperture of the light sheets), thereby enhancing the uniformity of the light sheet at the expense of thickness while avoiding beam clipping within FV1200. And then, a cylindrical lens with a focal length of 10 cm (CL-f10; LJ1567RM-B, Thorlabs) generated light sheets by focusing the elongated beams in only one direction (i.e., parallel to the optical table) while leaving the orthogonal axis collimated. The light sheets were relayed to the sample plane through a series of spherical lenses and an oil-immersion objective lens (OL1; UPlanFLN 40XO, *M* = 40×, NA = 1.3, *n*_1_ = 1.518, Olympus) in multiple 4f geometries. Explaining in more detail, the light sheets were first refocused by a 10-cm spherical lens (L-f10; AC254-100-B-ML, Thorlabs), whose back focal plane was positioned on the surface of a two-axis gimbal mirror (GM; GMB1/M, Thorlabs) that was further relayed to the galvanometric mirrors of FV1200 by two lenses (L-f50; ACT508-500-B-ML, L-f30; ACT508-300-B, Thorlabs) in a 4f geometry and then to the back aperture plane (i.e., the Fourier plane) of OL1 by two lenses, PL-f5 and TL-f18, built in the Olympus FV1200 and IX83 systems. Therefore, adjusting the GM’s angles could precisely control the light sheet’s xy-position in the sample space. In addition, CL-f10, L-f10, and GM were mounted on a translational stage that could change the beam position at the back-aperture plane of OL1, thereby controlling the y-directional tilt angle of the light sheets in the sample space. The oblique light sheets formed an angle of 30 degrees with the coverslip along the y-axis. The resulting light sheets had an approximate width of 20 μm, a thickness of 0.4 μm, and a uniform length of 30 μm (Fig. 2 and figs. S1C, S2, and S7). A two-dimensional galvanometric scanner (FV1200 linked with IX83, Olympus) was used to scan the light sheets along the y direction (GV_y_). The x-direction galvanometric scanner (GV_x_) was used to enhance light-sheet uniformity through dithering (further explained below) and to image over a large field of view via stitching.

The nonlinear optical signals generated along the oblique light sheets were collected by the same primary objective lens, OL1, and propagated through the detection path, which was common to the illumination path until it was separated by a dichroic mirror (FF699-FDi01-t1, Semrock), to form intermediate images by a secondary air objective lens (OL2, MPLAPON60X, *M* = 60, NA = 0.9, *n*_2_ = 1.0, Olympus). In oblique light-sheet microscopy, it is critical that both the lateral and axial magnifications of the intermediate image match the refractive index ratio *n*_1_/*n*_2_ (=1.518/1.0 in this study) to satisfy both the Abbe and Herschel’s conditions for spherical-aberration-free three-dimensional imaging. Our system’s net magnification of the intermediate image (1.44×) is nearly close to *n*_1_/*n*_2_ (∼5% mismatch), which is acceptable over the axial region of interest of ∼20 μm (fig. S4) (*61*).

A tertiary water-immersion objective lens (OL3, LUMFLN60XW, *M* = 60, NA = 1.1, *n*_3_ = 1.333, Olympus), closely facing OL2, reimaged the intermediate image onto the CMOS sensor. OL2 and OL3 were tilted by the same angle as the oblique light sheet so that the two-dimensional image of the oblique light sheet plane could be focused on the CMOS sensor without being tilted. A refractive-index-mismatch interface between OL2 and OL3 (fig. S1B) was used to achieve high collection efficiency and resolution at the tilted geometry (*10*). Because our OL3’s working distance (1.5 mm) was shorter than that used in the previous study, the air-water interface between OL2 and OL3 could be achieved by filling the narrow space between OL3 and a coverslip with water drops, without using any custom water chamber (fig. S1B). OL2 and OL3 were mounted on 3-axis stages, and the coverslip was mounted on a 2-axis stage. These components provided sufficient degrees of freedom for optical alignment, enabling precise relay of the image plane to the CMOS sensor. The relayed image passed through a tube lens (TL-f20, TTL200-S8, Thorlabs), a high-speed filter wheel (FW103M, Thorlabs), and a CMOS camera (ORCA-Flash4.0 V3, Hamamatsu).

Automated 3D OLS-NLOM image acquisition requires fast, precise control of the light-sheet-scanning galvanometric mirror (GV). However, the commercial 2D galvanometric scanner system (FV1200, Olympus) that we used to change the light sheet’s position provided only limited control, although sufficient for conventional raster scans. Especially, the dwell time of GV_x_ and GV_y_ (i.e., the pixel-to-pixel raster-scan speed) cannot be increased from the default maximum value (200 µs), which is way faster than the CMOS camera’s maximum acquisition speed; and moreover, it is impossible to raster scan only one mirror (either GV_x_ or GV_y_) without changing the other mirror position.

Nevertheless, we could develop a simple automated 3D OLS-NLOM image acquisition method using the native raster-scanning functions of FV1200 to control the light-sheet’s “dithering” (in x-direction by GV_x_) and “scanning” (in y-direction by GV_y_) motions (fig. S2B). Upon acquisition start, the light sheet was repeatedly dithered (i.e., in the x-direction) with a 0.39 µm motion range, followed by a 78-nm-step scan (i.e., in the y-direction) using the FV1200’s available 2D raster-scanning function. The CMOS exposure, precisely synchronized with FV1200, was open for 5 such consecutive motion sequences of the light sheet to acquire a 2D section image. In this acquisition scheme, a 2D OLS-NLOM section image therefore represents a time-integrated signal from a dynamic light sheet, both dithered and scanned by 0.39 µm. The light sheet’s dithering motion resembles the light-sheet pivoting technique to reduce stripe artifacts and thus improve illumination uniformity (*11, 62*). Furthermore, the dithering repetition number determined the net exposure time of the CMOS for a 2D section image and was chosen based on the sample-dependent optimal imaging conditions (e.g., 60 for fixed samples when image quality is preferred, or 10 for live samples when imaging speed is preferred). The micro-step (0.39 µm) scanning motion (i.e., in the y-direction, fig. S2B) of the light sheet during a 2D section image acquisition could lower the axial resolution of OLS-NLOM in principle, but the effect would be minor in practice, considering the comparable thickness of the light sheet (figs. S1C and S7), while improving illumination uniformity and nonlinear signal strength as a compromise. By driving the FV1200 scanner stepwise along the y-direction, up to 408 consecutive 2D section images were acquired with an average section-to-section spacing of 0.39 µm, enabling 3D volume reconstruction without mechanical movement of the microscope’s sample stage. The resulting OLS-CARS images were consistent with conventional PT-CARS images (fig. S4).

For two-color imaging, a high-speed filter wheel was integrated into the acquisition sequence to alternate detection filters between adjacent section exposures. Immediately before transitioning to the next 2D section image acquisition, the camera exposure was ended approximately 100 ms earlier than in single-color imaging, and this interval was used for filter switching that required 60–80 ms. Two-color imaging was performed by alternating OLS-CARS (FF01-650/60-25, Semrock) and OLS-TPF imaging (Hoechst 33342; FF01-575/59-25, Semrock). OLS-TPF imaging of fluorescent beads was performed using an FF01-650/60-25 (Semrock) filter.

For the chemical-dependence measurement experiments, the pump wavelength was set to 815, 802, and 790 nm, corresponding to Raman shifts of 2655, 2853, and 3043 cm^−1^, respectively. The images were compared after correction for wavelength-dependent variations in the power at the sample plane and the transmittances of the optical components.

Point-scanning NLOM (PT-NLOM), described in detail in our previous work (*59, 60*), was used as a complementary method in this study. A forward-detection geometry was used because of stronger emission signals in imaging bulky systems (*30*). Two-color PT-NLOM imaging was performed with two photomultiplier tubes (CARS, FF01-655/40-32, Semrock; TPF for Hoechst 33342, FF505-SDi01, Semrock).

### Image deskewing and 3D reconstruction

The 6.5 μm pixel size of the CMOS camera, with a total image magnification of 96×, yielded a pixel spacing of 67.71 nm in the sample plane, which we chose as the basic voxel size for image processing. A raw three-dimensional OLS-NLOM image stack consisted of 2D images of regularly spaced parallel oblique planes tilted 30 degrees from the coverslip surface, with the spacing determined by the scanning step size of the light sheet in the y-direction (Fig. 1E, and fig. S2B). A 3-D image volume was reconstructed from a raw OLS-NLOM image stack by deskewing with a pixel-interpolation method (*11*).

Typically, a scanned 3D volume consisted of 408 sectional images acquired with a y-scan step size of 0.39 µm, as described in the previous section. The volumetric acquisition time was 0.96 or 1.91 min per volume for live 3T3-L1 cell imaging, 1.91 min per volume for live RMCS imaging, 2.87 min per volume for microparticle imaging, and 5.74 min per volume for fixed samples and onion epidermal cell wall imaging.

### Liquid lens chromatic aberration control

Precise spatial alignment between the pump and Stokes light sheets was required for efficient CARS signal generation. Multiple lenses in the OLS-NLOM optical path caused spatial misalignment at the sample plane due to chromatic aberration. A liquid lens (EL-10–30-C-VIS-LD-MV, Optotune) was used in the pump beam path to correct chromatic aberration (*60*). Initially, OLS-TPF raw images of rhodamine 6G showed that the Stokes (1040 nm) light-sheet width was smaller than the pump (802 nm) light-sheet width. This mismatch was adjusted by tuning the optical power of the liquid lens in the pump path (fig. S2). Comparison of the FWHMs showed that the two widths were most closely matched near 0.12 diopter (dpt). The effect of liquid-lens tuning was further examined using 3-μm polystyrene (PS) beads embedded in agarose gel. Maximum-intensity projections in the xy-plane were obtained at varying optical powers, showing that the widths of the OLS-CARS images decreased with increasing optical power (fig. S3A). Accordingly, particles located away from the center became less visible (fig. S3B), whereas the intensities of particles near the center increased (fig. S3C). Consistently, the optical power near 0.12 dpt well preserved the signals from particles near the edge, while the central intensity also reached the maximum. This adjustment was critical to improving the spatiotemporal overlap of the excitation beams and maximizing the nonlinear optical signal.

### Microparticles embedded in agarose gel

We used 500-nm fluorescent beads (T7281, TetraSpeck Microspheres, Invitrogen) and 3-μm polystyrene beads (PP-30-10, Spherotech) to validate the performance of OLS-TPF and OLS-CARS, respectively. Two coverslips were fixed onto a glass slide with a spacing of 1–2 cm between them. The gap was covered with another coverslip and sealed with Scotch tape to create a chamber with a thickness corresponding to the coverslip. A 1% (w/v) agarose solution in distilled water was prepared using low-melting-point agarose (16520-050, Invitrogen), heated until fully melted, cooled slightly, mixed with the microparticles, and loaded into the coverslip chamber. The agarose solution concentration was chosen to yield a refractive index close to that of water. OLS-TPF measurements were performed using only the 802-nm pump beam for the 500-nm fluorescent bead samples, as shown in Fig. 2 (A and B). OLS-CARS measurements were performed at time zero using both the 802-nm pump beam and the 1040-nm Stokes beam for the 3-μm polystyrene bead samples, as shown in Fig. 2 (C and D).

### Onion epidermal cell wall

Onion epidermal cell wall samples were obtained from the abaxial epidermis of the inner layers of *Allium cepa* purchased from a local grocery store, following the protocol published previously (*33*). The abaxial epidermis from layers deeper than the fifth inner layer was selected to obtain cells of appropriate size. A rectangular region was gently scored with a razor blade, and the abaxial epidermis was peeled off with tweezers and placed onto a coverslip. The onion epidermal cell wall was placed between a glass slide and a coverslip. Distilled water was added to the gap to keep the sample immersed, and the four edges of the coverslip were sealed with nail polish.

### Spontaneous Raman mapping

The resonance spectral window *W_R_*(ω) of the pump-Stokes pulses was defined as follows (*35*):

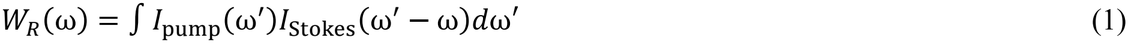

Here, *I*_pump_ and *I*_Stokes_ are the spectral intensity profiles of the pump and Stokes pulses, respectively, and ω is the angular frequency of light. The weighted Raman intensity within the pump-Stokes resonance window was calculated using the spontaneous Raman spectrum as follows (*35*):

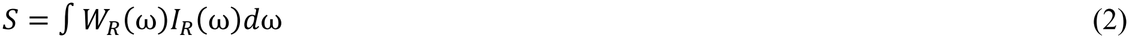

Here, *I*_R_ denotes the spontaneous Raman spectral intensity. Pixel-resolved spectra of onion epidermal cell walls and 3-μm polystyrene beads were acquired by confocal Raman mapping (inVia Qontor, Renishaw), and their window-weighted Raman intensities were calculated for each pixel to be compared to the CARS images (Fig. 3, I and J and fig. S5).

### 3T3-L1 adipocytes differentiation

3T3-L1 preadipocytes, obtained from the Korean Cell Line Bank (KCLB, Seoul, Korea), were cultured in Dulbecco’s Modified Eagle Medium (DMEM, HyClone) supplemented with 10% bovine calf serum (BCS, GIBCO) and 1% penicillin-streptomycin (HyClone) at 37℃ in a humidified atmosphere containing 5% CO_2_. 3T3-L1 preadipocytes were differentiated into adipocytes based on the previously published protocol (*36*). Briefly, preadipocytes were grown in 10% BCS/DMEM until reaching confluence. Two days post-confluence (day 0), differentiation was initiated by replacing the medium with an induction cocktail (10% fetal bovine serum (FBS)/DMEM) containing 0.5 mM isobutylmethylxanthine (IBMX), 1 μM dexamethasone, and 10 μg/ml insulin (all from Sigma-Aldrich). After 48 hours, the cells were maintained in 10% FBS/DMEM supplemented with 1 μg/ml insulin. Thereafter, the medium was refreshed every two days with the same insulin-containing 10% FBS/DMEM to sustain the differentiation process. Imaging was performed on day 1 after differentiation to study lipid-droplet systems, during which ∼1–3 μm lipid droplets were abundant within cells. For fixation, 3T3-L1 adipocytes were incubated with 4% paraformaldehyde (PFA) for 15 minutes at room temperature and washed twice with phosphate-buffered saline (PBS). Fixed cells were stained with Hoechst 33342 (Thermo Scientific, 62249) for 15 min and washed twice with PBS before imaging.

### Renal mesangial cell spheroid culture

Renal mesangial cells were purchased from the American Type Culture Collection (ATCC, Manassas, VA, USA). Cells were cultured in DMEM (Gibco, Waltham, MA, USA) with 15% FBS and 0.4 mg/ml G418. Cells were cultured in 5% CO_2_ at 37℃ in a humidity chamber. For three-dimensional RMCS formation, cells (50 cells per well) were seeded into a 96U well plate with a round (U-shaped) bottom and super-low cell attachment (Thermo Scientific, Waltham, MA, USA), and incubated for 72 h. For fixation, RMCSs were incubated with 4% PFA for 2 h at room temperature. Fixed RMCSs were stained with Hoechst 33342 (Thermo Scientific, 62249) for 1 h and washed twice with PBS before imaging.

### Lipid droplets (LDs) dynamics analysis

LD particles were identified and tracked using u-track3D software (*39*). Because CARS intensity showed strong dependence on particle size, the trajectories appeared discontinuous in some cases when particles in the same region were tracked using a uniform detection setting. Therefore, the software-based tracking was complemented by manual tracking to connect multiple trajectories that indeed corresponded to the same particle. Only the LDs that were tracked with sufficient continuity during the imaging period were included in the mean square displacement (MSD) analysis. MSD was defined as MSD(τ) = <|**r** (*t* + τ) – **r** (*t*)|^2^>, where **r** (*t*) is the position at time *t* and τ is the time lag. For three-dimensional MSD analysis, the trajectories were fitted with MSD(τ) = 6*D*τ^α^, whereas decomposed one-dimensional MSD analysis was carried out with MSD (τ) = 2*D*τ^α^, and only trajectories with *R*^2^ > 0.8 were included. Here, *D* is the diffusion coefficient, and α is the anomalous diffusion exponent.

### Focal field calculation

We employed the Debye-Wolf diffraction integral to calculate the point spread function of light focused by a high-numerical-aperture lens (*29*). The vectorial electric field of a laser beam at the incident pupil of the objective lens can be generally represented by **E**_inc_ = *A*_inc_*ê*, where *ê* is a polarization vector, and the scalar field *A*_inc_ for point-scanning and oblique light-sheet excitation is given by *A*_PT_ and *A*_OLS_, respectively, as follows.

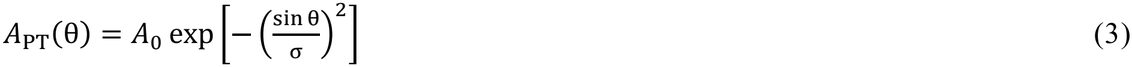

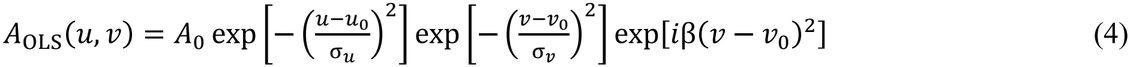

For point-scanning excitation, the incident pupil field *A*_PT_(θ) was described by a Gaussian profile, where *A*_0_ is the field amplitude, θ is the polar angle, and σ determines the angular width of the Gaussian beam. For oblique light-sheet excitation, the incident pupil field *A*_OLS_(*u*, *v*) was described by a sharply elliptical Gaussian profile with a quadratic phase term applied along one axis. Here, *u* and *v* are the parameters of pupil coordinates defined by *u* = sin θ cos **φ** and *v* = sin θ sin **φ**, respectively, and **φ** is the azimuthal angle in the pupil. In this expression, *u*_0_ and *v*_0_ denote the beam-center positions in the pupil coordinate system to describe the oblique plane, σ*_u_* and σ*_v_* denote the Gaussian widths along the *u* and *v* directions, respectively, and β denotes the coefficient of the quadratic phase term.

In typical light-sheet microscopy, the effective numerical aperture is often controlled by a slit, and the corresponding pupil function is approximated by a rectangular profile. However, the beam was shaped only with cylindrical/spherical lenses to minimize power loss in this study, and the pupil function was defined accordingly. The pupil functions for linearly polarized (in the x-direction) light were applied to the Debye-Wolf diffraction integral, and the focused complex vector electric field **E**(**r**) by an objective lens was obtained by numerical evaluation of the double integral over the pupil domain. Here, **r** denotes the position in the image space, and the calculated field **E**(**r**) represents the spatial intensity and phase distributions near the focus.

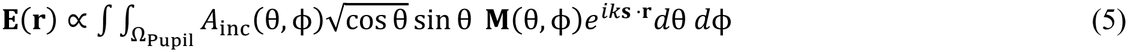

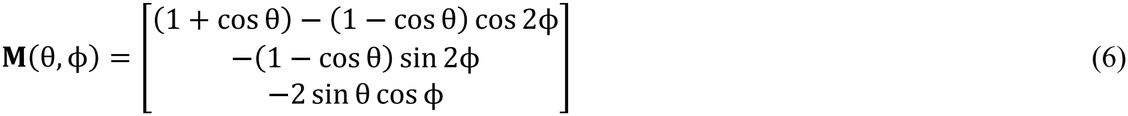

Here, **s** is the unit propagation vector in the spherical coordinate system, defined as **s** = sin θ cos ϕ **x̂** + sin θ sin ϕ **ŷ** + cos θ **ẑ**, and *k* is the wave number, determined by the wavelength and the refractive index of the immersion medium. To simplify the Debye-Wolf calculation, we assumed an index-matched condition between the immersion medium and the sample medium, thereby neglecting the refraction at the interface. The numerically extracted Gouy phase shift was calculated as 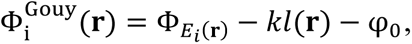 where 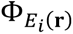 is the phase of the calculated complex electric field for each polarization direction (*i*), *l*(**r**) is the length of the position vector **r** projected along the propagation direction, and φ_0_ is a constant phase offset. *l*(**r**) was defined along the axial direction for point-scanning excitation and the tilted path of the maximum-intensity ridge for oblique light-sheet excitation (*63*).

## Author contributions

H.K. and S.-H.L. conceived the original idea and supervised the project. G.L. analyzed the results and performed the experiments. J.-H.K. and K.-M.L. provided the samples. J.D.L. contributed to theoretical conceptualization. G.L., S.-H.L., and H.K. wrote the manuscript. All authors discussed the results and commented on the manuscript.

## Data, code, and materials availability

All data are available in the main text or the supplementary materials.

## Supplementary Materials

The PDF file includes:

Figs. S1 to S15

Legends for movies S1 to S10

**Other Supplementary Materials for this manuscript include the following:**

Movies S1 to S10

